# CDK1 inhibition triggers poleward forces acting on chromosome arms in mouse oocytes

**DOI:** 10.64898/2026.12.16.774128

**Authors:** Midori Kajitani, Miho Ohsugi

## Abstract

Chromosome segregation is driven primarily by pulling forces that spindle microtubules exert through kinetochores. Here we uncover a force that acts instead on chromosome arms. Inhibiting CDK1 in metaphase II-arrested mouse oocytes, without activating them, remodelled the spindle as in anaphase II and drove chromosomes poleward with their arms leading and their centromeres trailing, each chromosome moving to one or other pole at random. Sister chromatids often travelled together without separating, and depletion of the meiotic cohesin subunit REC8 accelerated migration, indicating that centromeric cohesion opposes the force. The movement required spindle microtubules but neither actin filaments nor dynein, and it did not occur in metaphase-arrested somatic cells. We propose that a poleward force acts on chromosome arms and is normally held in check by CDK1, and that it may contribute both to the fidelity and to the errors of chromosome segregation in oocyte meiosis.

## Introduction

Accurate segregation of replicated chromosomes is essential for the faithful transmission of genetic information to daughter cells. In eukaryotes, this process is driven primarily by spindle microtubules attached to kinetochores, which assemble either along the entire chromosome length in holocentric species or at a single defined region, the centromere, in monocentric species (Melters et al., 2012; Musacchio & Desai, 2017). During anaphase, kinetochore-bound microtubules generate pulling forces that move separated chromosomes toward the spindle poles (Asbury, 2017). To ensure that every chromosome is properly attached before segregation begins, the spindle assembly checkpoint (SAC) monitors kinetochore–microtubule attachment and delays anaphase onset by inhibiting the anaphase-promoting complex/cyclosome (APC/C) until all kinetochores are attached (McAinsh & Kops, 2023). Once the SAC is satisfied, the APC/C is released from inhibition and drives the metaphase-to-anaphase transition.

In most vertebrates, oocytes progress through meiosis I as in mitosis, with SAC satisfaction leading directly to anaphase onset, but then arrest at metaphase II until fertilization. In mouse oocytes, this arrest is maintained not by the SAC (Tsurumi et al., 2004) but by cytostatic factor (CSF), whose key component Emi2 inhibits the APC/C in a Mos–MAPK-dependent manner (Madgwick et al., 2006). A rise in cytoplasmic Ca²⁺, whether induced by fertilization or by artificial activation, triggers Emi2 degradation, releasing the APC/C and driving anaphase II onset. Moreover, the SAC in metaphase II oocytes is largely insensitive. Although complete spindle disassembly can still prevent the completion of meiosis II (Mihajlović et al., 2023; Tsurumi et al., 2004), misaligned chromosomes fail to recruit MAD2 and do not delay anaphase II onset (Mihajlović et al., 2023). Consequently, a Ca²⁺ rise can trigger anaphase II onset even when kinetochore–microtubule attachments are compromised.

Notably, chromosomes can move toward spindle poles even without functional kinetochores (Warecki & Sullivan, 2020). In crane fly spermatocytes, acentric chromosome fragments move poleward, probably driven by microtubule flux (LaFountain et al., 2001), and in *Drosophila* neuroblasts and polyploid cells, acentric fragments are reliably transmitted to daughter nuclei (Bretscher & Fox, 2016; Karg et al., 2017; Royou et al., 2010). In *Caenorhabditis elegans* oocytes, chromosomes are segregated largely independently of kinetochores through microtubule-dependent mechanisms (Dumont et al., 2010; Muscat et al., 2015). Most relevant to this study, DNA-coated beads and sperm chromatin, which cannot establish conventional kinetochore–microtubule attachments, move poleward during anaphase II in mouse oocytes in a dynein-dependent manner, whereas the poleward movement of meiotic chromosomes themselves does not require dynein (Deng et al., 2009). However, how such movement is regulated during meiotic exit remains poorly understood.

The activated APC/C targets multiple substrates for ubiquitin-mediated proteasomal degradation, the most critical of which are securin and cyclin B. Degradation of both proteins releases separase from inhibition, leading to cleavage of the cohesin complexes that physically link sister chromatids (Gorr et al., 2005; Stemmann et al., 2001; Uhlmann et al., 1999). Cyclin B degradation also inactivates CDK1 (Glotzer et al., 1991; Murray et al., 1989). Notably, cohesin cleavage alone is insufficient for proper chromosome segregation. In *Drosophila* embryos, artificial cleavage of cohesin triggers sister chromatid disjunction, but a normal anaphase occurs only when CDK1 is also inhibited (Oliveira et al., 2010). CDK1 inactivation further drives the extensive cellular reorganization that accompanies mitotic and meiotic exit, including central spindle formation, assembly of the cytokinetic machinery, and nuclear envelope reformation (Wurzenberger & Gerlich, 2011).

In mouse oocytes, however, meiotic exit is not governed by CDK1 inactivation alone. Acting downstream of the MAPK pathway, which remains active after oocyte activation, p90RSK sustains MASTL activity after CDK1 inactivation and thereby delays nuclear envelope reformation (Soeda et al., 2018). Moreover, to produce a small polar body, oocytes undergo an extreme form of asymmetric division that requires precise control of spindle position and orientation. In mouse oocytes, the metaphase II spindle lies close and parallel to the plasma membrane, and polar body extrusion requires the spindle to rotate while remaining beneath the membrane. Spindle positioning and rotation depend on the generation and reorientation of cytoplasmic streaming, which is driven by actomyosin activity induced both by CDK1 inactivation and by the Ca²⁺ oscillations triggered upon oocyte activation (Dehapiot et al., 2021; Totsuka et al., 2025). Thus, the cellular processes accompanying meiotic exit are coordinated not only by CDK1 inactivation but also by signaling pathways that act independently of CDK1.

To isolate the effects of CDK1 inactivation from the other events associated with oocyte activation, we inactivated CDK1 in metaphase II mouse oocytes with a chemical inhibitor, without activating the oocytes. Here we show that, unlike in somatic cells, CDK1 inhibition alone induces arm-driven poleward movement of chromosomes in mouse oocytes, with individual chromosomes moving to either pole at random and independently of dynein.

## Results

### CDK1 inhibition induces poleward chromosome movement in oocytes but not in somatic cells

To examine the consequences of CDK1 inactivation alone, we treated metaphase II-arrested mouse oocytes with 25 μM of the CDK1 inhibitor Ro-3306 (Vassilev et al., 2006). Upon parthenogenetic activation, chromosomes moved synchronously and smoothly toward the spindle poles. In contrast, CDK1 inhibition triggered a distinct mode of chromosome movement, in which chromosomes migrated asynchronously and to either pole at random (Fig. 1A, B). In both cases, one of the two chromosome clusters at the spindle poles was extruded as the second polar body. This was unexpected, because previous studies in somatic cell lines showed that CDK1 inhibition does not induce poleward chromosome migration in metaphase-arrested cells (Afonso et al., 2019; Potapova et al., 2006). Consistent with these reports, Ro-3306 treatment did not trigger chromosome segregation or poleward chromosome movement in HeLa cells arrested at metaphase with the proteasome inhibitor MG132, a condition in which cyclin B degradation is also blocked (Fig. 1C, D). We also examined the effect of CDK1 inhibition in metaphase I-arrested oocytes and found that chromosomes moved asynchronously toward the spindle poles, as in metaphase II oocytes (Fig. 1E-G). These results indicate that poleward chromosome migration upon CDK1 inactivation is not a universal consequence of CDK1 inhibition and may be specific to oocyte meiosis, where it occurs in both meiotic divisions.

**Fig. 1.**
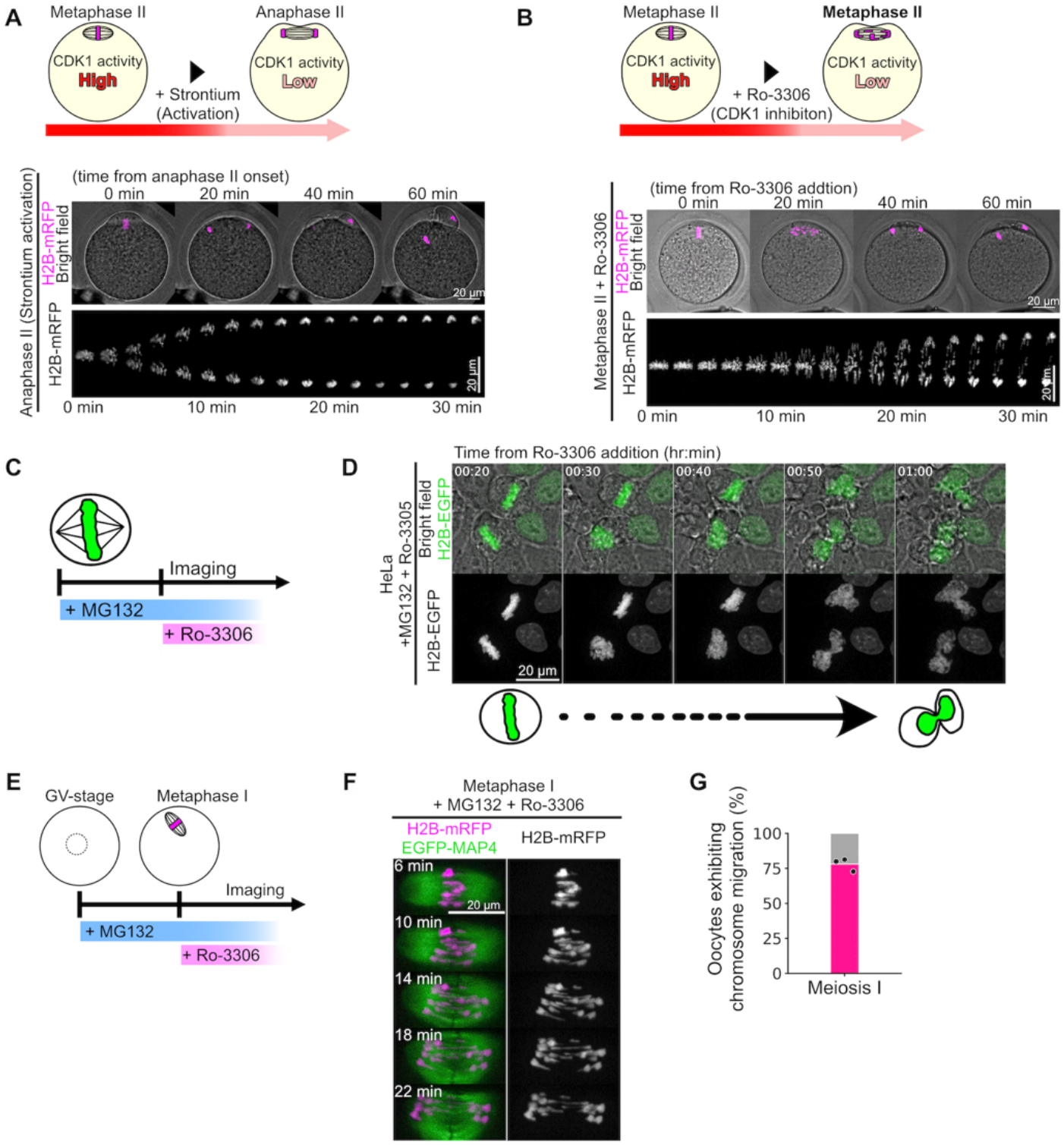
CDK1 inhibition induces chromosome migration in metaphase II-arrested mouse oocytes. (A) Schematic of the metaphase II-to-anaphase II transition (top) and time-lapse images of chromosome segregation during anaphase II after parthenogenetic activation with SrCl₂ (bottom). Time is relative to anaphase II onset. (B) Schematic of CDK1 inactivation by Ro-3306 treatment of metaphase II-arrested oocytes (top) and time-lapse images of H2B-mRFP-expressing oocytes (bottom). Time is relative to Ro-3306 addition. (C) Experimental scheme. HeLa cells were arrested at metaphase with MG132 and then treated with Ro-3306. (D) Time-lapse images of H2B-EGFP-expressing HeLa cells treated as in (C), with schematics below. Time is relative to Ro-3306 addition. (E) Experimental scheme. In vitro-matured oocytes were arrested at metaphase I with MG132 and then treated with Ro-3306 in the continued presence of MG132. (F) Time-lapse images of a metaphase I-arrested oocyte expressing H2B-mRFP and EGFP-MAP4, treated as in (E). Time is relative to Ro-3306 addition. (G) Percentage of oocytes showing chromosome migration 45 min after Ro-3306 addition (n = 53 oocytes, three independent experiments). Bars, mean; black dots, individual experiments.

### Chromosome movement depends on the extent of CDK1 inactivation

To assess whether this chromosome movement depends on the extent of CDK1 inactivation, we compared two concentrations of Ro-3306. Previous studies of mammalian oocytes have typically used 10 μM Ro-3306 to inhibit CDK1 activity (Cheng & Schuh, 2024; Jang et al., 2014; Wei et al., 2018; Xia et al., 2025). At this concentration, chromosomes also migrated toward the spindle poles, although both the onset and the progression of migration were delayed compared with oocytes treated with 25 μM RO-3306 (Fig. 2A). We next examined the effect of Ro-3306 on the timing of nuclear envelope reformation, using the accumulation of EGFP-tagged barrier-to-autointegration factor (EGFP-BAF), which is recruited to the chromosome surface at the onset of nuclear envelope reformation, as a marker for its early steps (Haraguchi et al., 2008; Mehsen et al., 2018; Soeda et al., 2018). In the presence of 25 μM Ro-3306, nuclear envelope reformation occurred significantly earlier than with 10 μM Ro-3306, and at a time comparable to that observed during anaphase II (Fig. 2A, B). These results indicate that 25 μM RO-3306 induces a CDK1-inactive state that more closely resembles the state reached during anaphase II than does 10 μM. Furthermore, treatment of metaphase II-arrested oocytes with 10 μM flavopiridol, a structurally unrelated CDK inhibitor that also targets CDK1 (Deep et al., 2018), induced chromosome migration toward the spindle poles similar to that observed with Ro-3306 (Fig. 2C). These results support the conclusion that this chromosome movement is induced by CDK1 inhibition rather than by an off-target effect of Ro-3306.

**Fig. 2.**
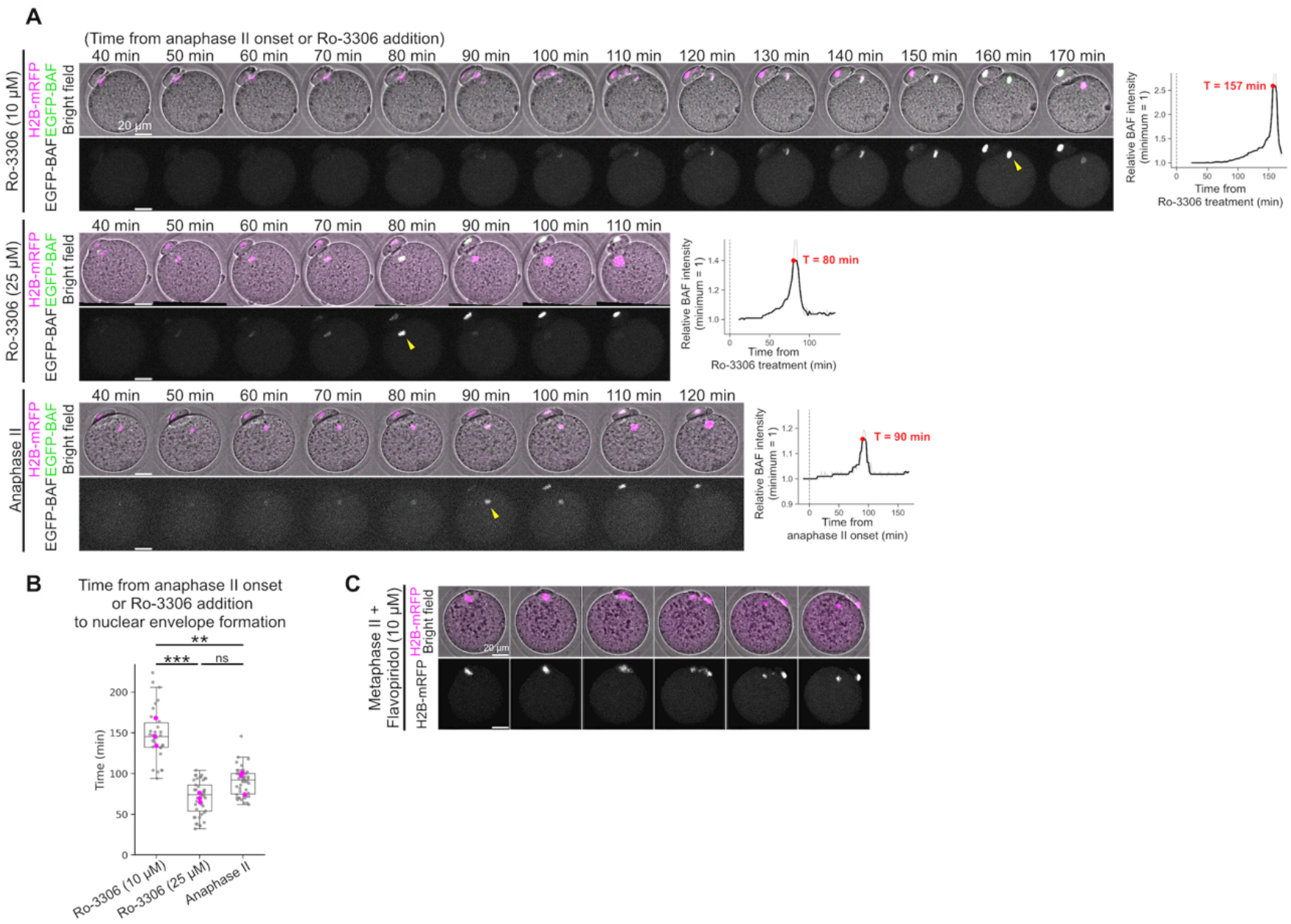
Confirmation of CDK1 inhibition by Ro-3306. (A) Time-lapse images of oocytes expressing H2B-mRFP and EGFP-BAF treated with 10 μM Ro-3306 (top) or 25 μM Ro-3306 (middle), or undergoing anaphase II after parthenogenetic activation (bottom). Time is relative to Ro-3306 addition or anaphase II onset. Plots show EGFP-BAF intensity in the corresponding oocyte (gray, raw; black, median-filtered; red circles, detected peaks). Peak timing was used to estimate nuclear envelope formation. (B) Time from anaphase II onset or Ro-3306 addition to nuclear envelope formation, from the peak timings in (A). Gray dots, individual oocytes; magenta dots, means of independent experiments; boxes, interquartile range; line, median. Act, n = 47; Ro-3306 (10 μM), n = 30; Ro-3306 (25 μM), n = 45. One-way ANOVA with Tukey’s test: 10 μM versus Act, p = 0.0044; 25 μM versus Act, p = 0.2231; 10 μM versus 25 μM, p = 0.0009. (C) Time-lapse images of an oocyte treated with 10 μM flavopiridol. Chromosome migration occurred in 13/13 oocytes (two independent experiments).

### Chromosome migration requires spindle microtubules but not actin or dynein

We next sought to determine the cytoskeletal basis of this process. In mouse oocytes, actin filaments are enriched within the spindle and contribute to chromosome segregation (Mogessie & Schuh, 2017). To examine the contribution of the actin cytoskeleton, oocytes were treated with the actin-depolymerizing drug latrunculin A. Under this condition, cytoplasmic and cortical actin filaments became undetectable, but chromosome transport upon CDK1 inhibition was unaffected (Fig. 3A-C). In contrast, partial disruption of spindle microtubules with low-dose nocodazole (12.5 ng/mL) markedly suppressed the chromosome migration induced by CDK1 inhibition (Fig. 3D, E). These observations indicate that chromosomes migrate toward the spindle poles in a manner that depends on spindle microtubules but not on actin filaments.

**Fig. 3.**
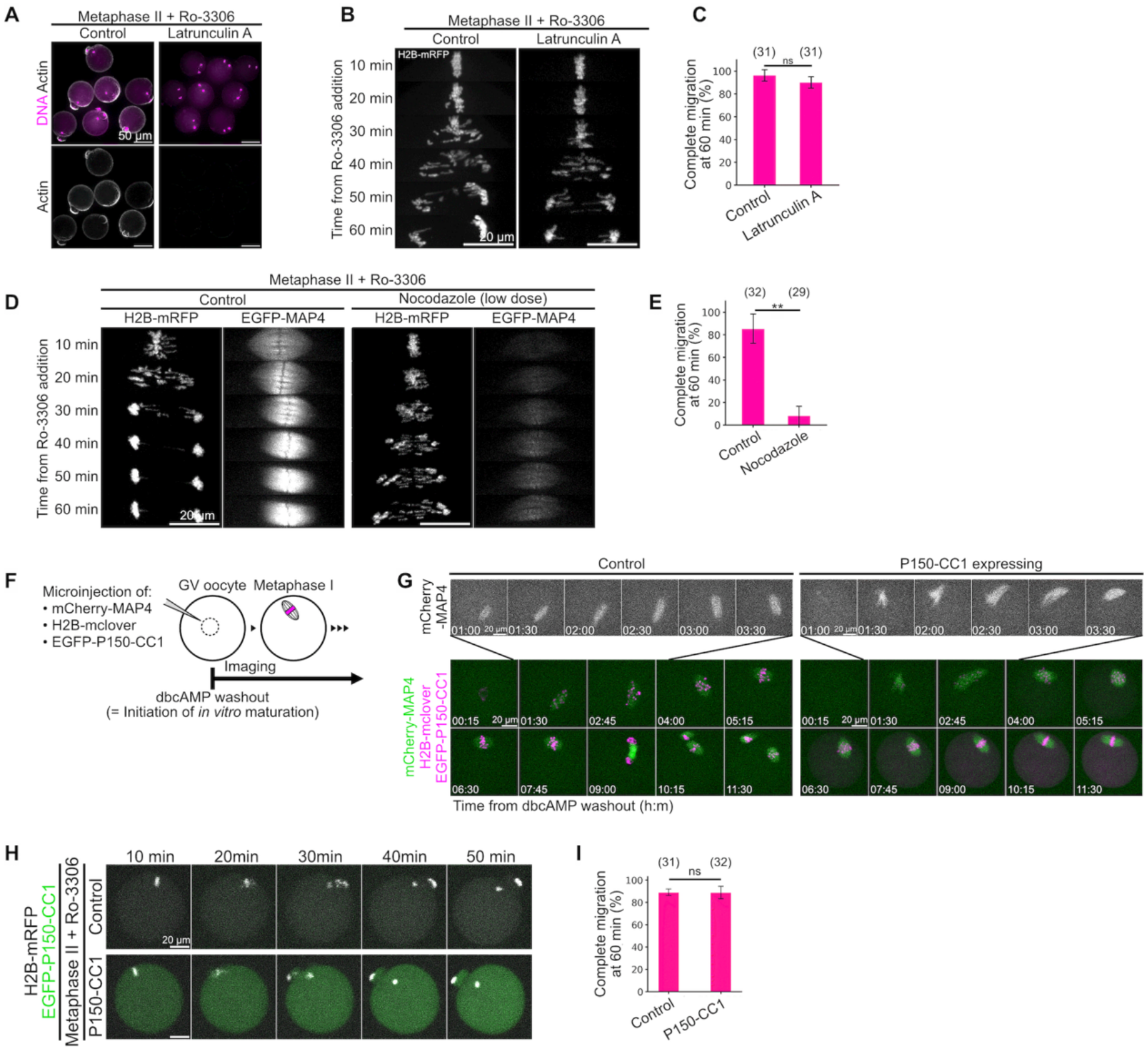
Chromosome migration induced by CDK1 inhibition depends on spindle microtubules but not on actin or dynein. (A) Metaphase II oocytes treated with Ro-3306 with or without latrunculin A, fixed 60 min after Ro-3306 addition and stained for DNA and actin. (B) Time-lapse images of H2B-mRFP-expressing oocytes treated as in (A). (C) Percentage of oocytes showing complete chromosome migration 60 min after Ro-3306 treatment, defined as the absence of chromosomes at the metaphase plate. Control, n = 31; latrunculin A, n = 31 oocytes; two independent experiments. Bars, mean ± s.d. Welch’s t-test, p = 0.342. (D) Time-lapse images of oocytes expressing H2B-mRFP and EGFP-MAP4 treated with Ro-3306 with or without low-dose nocodazole. (E) Percentage of oocytes showing complete chromosome migration, scored as in (C). Control, n = 32; nocodazole, n = 29 oocytes; three independent experiments. Bars, mean ± s.d. Welch’s t-test, p = 0.00189. (F) Experimental scheme. GV-stage oocytes were injected with mCherry-MAP4, H2B-mClover and EGFP-p150-CC1, released into in vitro maturation and imaged live. (G) Time-lapse images of control oocytes and oocytes expressing EGFP-p150-CC1 during maturation. The upper panel shows mCherry-MAP4 at enhanced contrast and higher temporal resolution. (H) Time-lapse images of metaphase II oocytes expressing H2B-mRFP alone or with EGFP-p150-CC1, after Ro-3306 treatment. (I) Percentage of oocytes showing complete chromosome migration, scored as in (C). Control, n = 31; EGFP-p150-CC1, n = 32 oocytes; three independent experiments. Bars, mean ± s.d.; Welch’s t-test, p = 0.975.

Previous studies have reported that in mouse anaphase II oocytes, dynein, a minus-end-directed microtubule motor, mediates the poleward transport of kinetochore-free chromatin, although the poleward movement of meiotic chromosomes themselves is dynein-independent (Deng et al., 2009). We therefore examined whether dynein contributes to the chromosome migration induced by CDK1 inhibition. To suppress dynein function, we used EGFP-p150-CC1, a dominant-negative inhibitor of the dynein-dynactin complex (King et al., 2003; Quintyne et al., 1999; Wu et al., 2018). When expressed in GV-stage oocytes, EGFP-p150-CC1 reproduced the spindle assembly defects during meiosis I previously reported for dynein inhibition (Clift & Schuh, 2015) (Fig. 3F, G), confirming that dynein function was effectively disrupted under our experimental conditions. Expression of EGFP-p150-CC1, however, did not prevent chromosome migration following CDK1 inhibition (Fig. 3H, I). These results indicate that the chromosome migration induced by CDK1 inhibition does not require dynein activity.

### CDK1 inhibition induces anaphase II-like spindle remodeling

To further assess the spindle microtubule dynamics induced by CDK1 inactivation, we quantified spindle microtubule intensity before and after Ro-3306 treatment. Twelve minutes after CDK1 inhibition, spindle microtubule intensity was significantly increased compared with that in untreated metaphase II oocytes (Fig. 4A, B). This observation suggests that CDK1 inactivation promotes changes in spindle microtubule organization, potentially including enhanced microtubule assembly or stabilization.

**Fig. 4.**
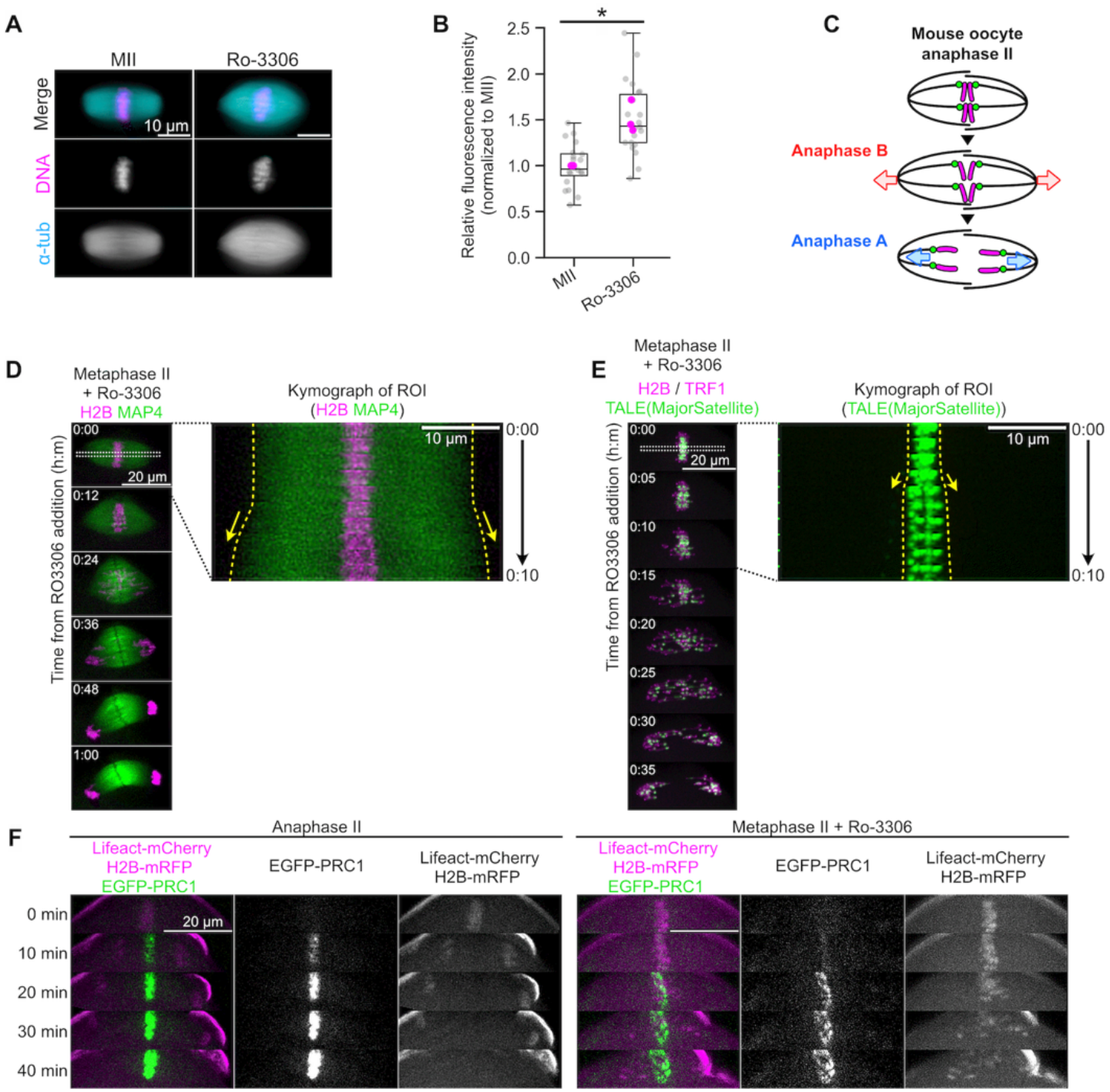
CDK1 inhibition induces anaphase-like spindle remodeling in metaphase II oocytes. (A) Oocytes stained for DNA and α-tubulin, fixed at metaphase II (MII) or 12 min after Ro-3306 treatment. (B) Total spindle microtubule fluorescence intensity in (A), background-subtracted and normalized to the mean of the MII group in each replicate. Gray dots, individual oocytes; magenta dots, means of independent experiments; boxes, interquartile range; line, median. MII, n = 20; Ro-3306, n = 22 oocytes; three independent experiments. Two-tailed Welch’s t-test on experimental means, p = 0.0366. (C) Chromosome segregation during anaphase II in mouse oocytes. Anaphase B, an increase in pole-to-pole distance, precedes anaphase A, driven by K-fiber shortening. (D) Time-lapse images of a metaphase II oocyte expressing H2B-mRFP and EGFP-MAP4 after Ro-3306 treatment. The kymograph (right) was generated from the boxed region at 00:00 and spans 10 min at 1-min intervals. Yellow dashed lines, spindle pole positions; yellow arrows, increases in pole-to-pole distance. (E) Time-lapse images of a metaphase II oocyte expressing TALE(MajorSatellite)-tdTomato, 3×EGFP-TRF1 and H2B-mClover after Ro-3306 treatment, with a kymograph as in (D). Yellow dashed lines, centromere positions; yellow arrows, increases in the distance between paired centromeres. (F) Time-lapse images of an anaphase II oocyte and a Ro-3306-treated metaphase II oocyte expressing Lifeact-mCherry, H2B-mRFP and EGFP-PRC1. Time is relative to anaphase II onset or Ro-3306 addition.

Further examination of spindle morphology suggested that the changes induced by CDK1 inhibition shared several features with those observed during anaphase II progression. Chromosome segregation is generally divided into two phases, anaphase A, in which sister chromatids separate through shortening of kinetochore fibers, and anaphase B, in which the distance between the spindle poles increases. In mouse oocyte meiosis II, anaphase B has been reported to precede anaphase A (FitzHarris, 2012) (Fig. 4C). Similarly, Ro-3306 treatment induced a modest increase in pole-to-pole distance within 10 min (Fig. 4D). This spindle elongation was accompanied by a simultaneous increase in the distance between sister centromeres (Fig. 4E). These observations suggest that CDK1 inhibition induces an anaphase B-like spindle remodeling process.

Another hallmark of anaphase spindle organization is assembly of the central spindle. Upon dephosphorylation following CDK1 inactivation, PRC1 accumulates at the plus ends of antiparallel microtubules in a KIF4-dependent manner and crosslinks them, thereby contributing to central spindle assembly and stabilization (Jiang et al., 1998; Kurasawa et al., 2004; Zhu et al., 2006). Consistent with this, CDK1 inhibition induced enrichment of EGFP-PRC1 at the spindle equator (Fig. 4F), suggesting the formation of anaphase II-like antiparallel microtubule bundles.

Together, these findings indicate that chromosome transport occurs in association with anaphase II-like changes in spindle organization.

### CDK1 inhibition induces chromosome-arm-leading migration

To determine how chromosomes were oriented during poleward migration upon CDK1 inhibition, we first examined centromere position by immunostaining for CENP-A, a centromere-specific histone variant. During anaphase II, CENP-A localized to the leading edge of segregating chromosomes (Fig. 5A). Surprisingly, in Ro-3306-treated oocytes, CENP-A localized to the trailing edge of migrating chromosomes (Fig. 5A), indicating that chromosomes move toward the spindle poles in a manner distinct from conventional kinetochore-driven segregation.

**Fig. 5.**
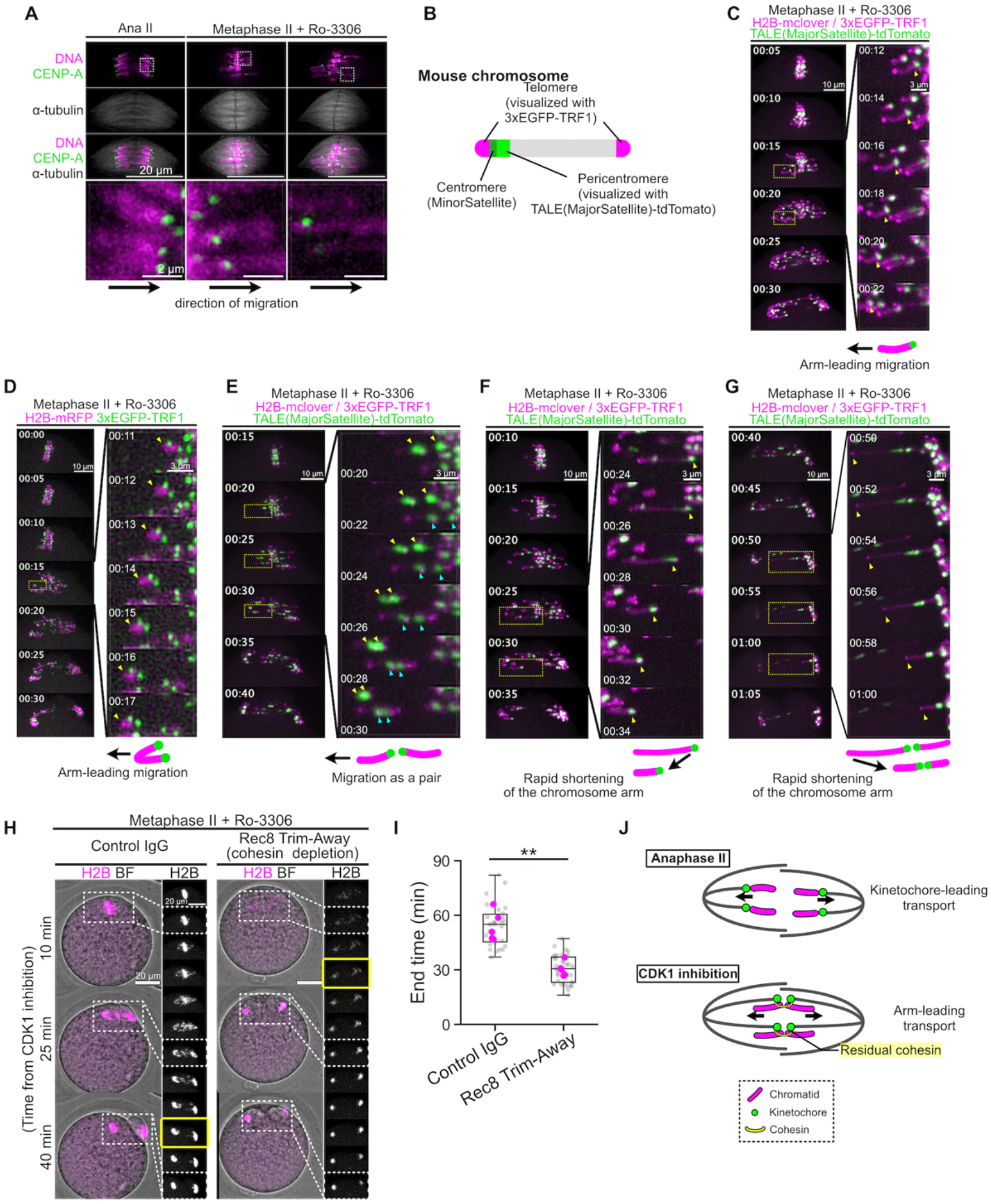
Chromosome migration induced by CDK1 inhibition suggests forces acting on chromosome arms. (A) An anaphase II oocyte (left) and Ro-3306-treated metaphase II oocytes (middle, right) stained for CENP-A, DNA and α-tubulin. Boxed regions are enlarged below. Arrows indicate the direction of chromosome movement (left to right). (B) Structure of a mouse chromosome. Mouse chromosomes are telocentric, with telomeric repeats at both ends, visualized here with 3×EGFP-TRF1. Internal to one telomere lie the centromeric minor satellite and the pericentromeric major satellite repeats, visualized with TALE(MajorSatellite)-tdTomato. (C-G) Time-lapse images of Ro-3306-treated metaphase II oocytes expressing TALE(MajorSatellite)-tdTomato, 3×EGFP-TRF1 and H2B-mClover (C, E-G) or 3×EGFP-TRF1 and H2B-mRFP (D). Boxed regions are enlarged on the right, with schematics below each series. Yellow arrowheads mark the centromeric region of a chromosome migrating with its centromere trailing (C), a V-shaped chromosome migrating with both telomeres trailing (D) and chromosomes undergoing rapid shortening during migration (F, G). In (E), yellow and cyan arrowheads mark the centromeric regions of paired sister chromatids migrating toward the same pole. (H) Time-lapse images of metaphase II oocytes expressing H2B-mRFP and Halo-TRIM21, injected with control IgG (left) or anti-REC8 antibody (right) and treated with Ro-3306. The boxed region is enlarged on the right. Time is relative to Ro-3306 addition. Yellow boxes mark completion of chromosome migration, defined as the departure of the last chromosome from the spindle center. (I) Time from Ro-3306 addition to completion of chromosome migration, scored as in (H). Gray dots, individual oocytes; magenta dots, means of independent experiments; boxes, interquartile range; line, median. Control IgG, n = 30; anti-REC8, n = 36 oocytes; five independent experiments. Two-tailed Welch’s t-test on experimental means, p = 0.0014. (J) Model comparing chromosome movement during anaphase II and after CDK1 inhibition. During anaphase II, cohesin cleavage allows sister chromatids to separate and move with kinetochores leading. After CDK1 inhibition, cohesin is largely uncleaved, and residual cohesion is proposed to oppose forces acting on chromosome arms, so that the arms move poleward while kinetochores trail.

To further characterize chromosome orientation during transport in CDK1-inhibited oocytes, we visualized telomeres and centromeres using 3×EGFP-TRF1 and TALE(MajorSatellite)-tdTomato (Miyanari et al., 2013; Takenouchi et al., 2024), respectively, and performed live-cell imaging (Fig. 5B). Consistent with the CENP-A staining, chromosomes often migrated with their centromeric regions at the rear and their centromere-distal telomeres at the leading edge of the moving chromosome mass (Fig. 5C). Visualization of telomeres alone revealed that in some cases both telomeres of a single chromatid trailed behind while the central region of the chromosome arm led the movement, resulting in a bent, V-shaped configuration (Fig. 5D). Because mouse chromosomes are telocentric (Fig. 5B), this configuration indicates that the centromeric region was also retained at the rear. These observations suggest that chromosome movement was led by the chromosome arms rather than by the telomeres. Sister chromatids frequently migrated toward the same spindle pole without undergoing obvious separation (Fig. 5E), and such chromosomes occasionally underwent transient arm elongation followed by rapid shortening during migration (Fig. 5F, G). The transient elongation suggests that the chromosome arms were stretched by poleward forces while centromeric cohesion held the sister chromatids together, and the subsequent rapid shortening suggests that this restraint was eventually overcome. These observations suggest that the direction of arm-driven chromosome movement is random with respect to the two spindle poles, and that sister chromatid cohesion at the centromere impedes movement when the sisters are pulled toward opposite poles. To test whether residual cohesion restrains chromosome movement, we depleted the meiotic cohesin subunit REC8 by Trim-Away (Clift et al., 2017) before CDK1 inhibition. Under this condition, chromosome migration was completed significantly faster than in control oocytes (Fig. 5H, I).

Taken together, these results lead us to propose that CDK1 inactivation triggers arm-based poleward chromosome movement through microtubule-dependent mechanisms. Because centromeric cohesion is maintained, the centromeric region remains near the equatorial plane even as the chromosome arms move toward the poles (Fig. 5J). Chromosomes ultimately reach the poles either when sister chromatids are pulled in the same direction or when the forces acting on the chromosome arms overcome centromeric cohesion, as suggested by the transient arm elongation and subsequent shortening described above (Fig. 5F, G).

## Discussion

In this study, we found that inactivation of CDK1 alone is sufficient to drive mouse oocyte chromosomes toward the spindle poles. This movement differs from conventional chromosome segregation in anaphase II in several respects. First, it is led by the chromosome arms rather than by the kinetochores. Second, sister chromatids often move together without separating, indicating that centromeric cohesion remains intact. Consistent with this interpretation, CDK1 inhibition alone is not expected to induce substantial cohesin cleavage (El Jailani et al., 2025; Nabti et al., 2008). The increase in the distance between sister centromeres that accompanied spindle elongation (Fig. 4E) is therefore better explained by passive stretching of cohesed sisters than by the loss of cohesion. Third, the movement is unaffected by complete depolymerization of actin filaments, even though spindle actin contributes to the fidelity of chromosome segregation in mouse oocytes (Mogessie & Schuh, 2017). This argues that the arm-driven force operates independently of the actin-dependent mechanisms that support kinetochore-microtubule attachment. A requirement for CDK1 inactivation in chromosome movement has also been noted in *Drosophila* embryos, where artificial cohesin cleavage triggers sister chromatid disjunction but a normal anaphase occurs only when CDK1 is additionally inhibited (Oliveira et al., 2010). Our findings extend this by showing that, in oocytes, CDK1 inactivation alone is sufficient to move chromosomes poleward even while cohesion is retained.

The molecular basis of this force remains unclear. Our results show that the movement requires spindle microtubules but is independent of dynein, which distinguishes it from the poleward transport of kinetochore-free chromatin in anaphase II oocytes (Deng et al., 2009). Candidate mechanisms include chromokinesins bound along chromosome arms and forces generated by microtubule polymerization or depolymerization (Asbury, 2017; Dumont et al., 2010), although how CDK1 restrains such activity remains to be determined.

Why this force is not revealed in somatic cells also remains unclear. One possibility is that it depends on the architecture of acentrosomal spindles, in which chromosomes make extensive lateral contacts with microtubules along their arms, in contrast to the kinetochore fibre-dominated interface of centrosomal mitotic spindles (Muscat et al., 2015; Schuh & Ellenberg, 2007). Examining additional cell types, and arrest conditions other than proteasome inhibition, will be needed to test this.

The physiological role of this force remains to be established. In mouse oocytes, the SAC is largely insensitive to misaligned chromosomes, and anaphase II can proceed even when kinetochore-microtubule attachments are compromised (Mihajlović et al., 2023). Under such conditions, an arm-driven poleward force could help prevent chromosomes from being left behind on the spindle. Because this force sends chromosomes to either pole at random, however, it may also contribute to aneuploidy. Whether it acts as a backup mechanism, a source of error, or both will require methods to perturb it specifically. Identifying the molecular effector of the arm-driven force, and determining how CDK1 keeps it in check, will be essential to establish its physiological significance.

## Materials and Methods

### Animals

Female ICR mice (Crl:CD1(ICR); Charles River Laboratories, Yokohama, Japan) were used in this study. All animal experiments were approved by the Animal Experimentation Committee of the Graduate School of Science, The University of Tokyo (approval no. A2024S009 and A2024S015), and conducted in accordance with the institutional guidelines for animal use.

### Oocyte collection

For metaphase II oocytes, superovulation was induced in 8- to 12-week-old females by intraperitoneal injection of 5 IU pregnant mare serum gonadotropin (PMSG; ZENOAQ) followed 48 h later by 5 IU human chorionic gonadotropin (hCG; Aska Animal Health). Oocytes were collected from the oviductal ampullae 16-18 h after hCG, and cumulus cells were removed in M2 medium (M7167; Sigma-Aldrich) containing hyaluronidase (100 μg/mL; H4272; Sigma-Aldrich). Denuded oocytes were cultured in M16 medium (M7292; Sigma-Aldrich) or a laboratory-prepared equivalent, under liquid paraffin (26137-85; Nacalai Tesque) at 37 °C in a humidified atmosphere of 5% CO₂.

For GV-stage oocytes, ovaries were collected 48 h after PMSG injection, and oocytes were released and handled in M2 medium containing 150 μM dibutyryl cyclic AMP (dbcAMP; D4228; TCI). Cumulus cells were removed mechanically with a glass pipette of 70-80 μm inner diameter. Oocytes were cultured in KSOM medium (R-B075; ARK Resource) containing 150 μM dbcAMP to maintain GV arrest, and matured in vitro for 12-14 h in KSOM without dbcAMP. Culture was under liquid paraffin at 37 °C in a humidified atmosphere of 5% CO₂.

### mRNA preparation

Expression constructs were based on pcDNA3.1 plasmids (a gift from Dr Kazuo Yamagata) carrying a T7 promoter upstream and a poly(A) sequence downstream of the open reading frame. Templates were prepared either by linearizing the plasmids with a restriction enzyme downstream of the poly(A) sequence or by PCR with primers annealing upstream of the T7 promoter and downstream of the poly(A) sequence. mRNAs were synthesized with the RiboMAX Large Scale RNA Production System (P1320; Promega) supplemented with Ribo m⁷G Cap Analog (P1711; Promega) or with the mMESSAGE mMACHINE T7 Transcription Kit (AM1344; Thermo Fisher Scientific), according to the manufacturers’ instructions. RNAs were purified by phenol-chloroform extraction, NucleoSpin RNA Clean-up (740948; MACHEREY-NAGEL) or the RNeasy MinElute Cleanup Kit (74204; Qiagen).

### Microinjection

Metaphase II oocytes were injected in M2 medium and GV-stage oocytes in M2 medium containing 150 μM dbcAMP, at 25 °C using a piezo-driven micromanipulator (Prime Tech). Several picolitres of mRNA solution were injected per oocyte. Oocytes were left for 10 min at room temperature to allow plasma membrane resealing and then transferred to M16 medium (metaphase II) or KSOM medium containing dbcAMP (GV stage).

Metaphase II oocytes were cultured at 37 °C in 5% CO₂ for 3.5-4 h before live-cell imaging, or for 5-5.5 h in Trim-Away experiments to allow sufficient target depletion. For GV-stage oocytes, in vitro maturation was initiated within 2 h of injection by transfer to KSOM medium without dbcAMP, after which oocytes were either imaged live or returned to the incubator.

The mRNAs used are listed in Table 1. Concentrations of mRNAs purified by phenol-chloroform extraction were not determined. Expression of fluorescent markers was kept at the minimum required for imaging, whereas EGFP-p150-CC1 mRNA was injected at the highest amount that did not compromise expression of other markers such as H2B-mRFP.

**Table 1.** mRNA constructs used in this study.

| **mRNA** | **Purpose** | **concentration (ng/µL)** | **Source** |
|---|---|---|---|
| Lifeact-mCherry | Actin visualization | Not determined | Generated in our laboratory |
| EGFP-MAP4 | Microtubule visualization | Not determined | Generated in our laboratory |
| H2B-mRFP1 | Chromosome visualization | 50 | Gift from Dr. Hiroshi Kimura (Hayashi-Takanaka et al., 2009) |
| H2B-mClover | Chromosome visualization | 50 | Generated in our laboratory |
| 3xEGFP-TRF1 | Telomere visualization | Not determined | Gift from Dr. Tomoya Kitajima |
| TALE(MajorSatellite)-tdTomato | Centromere visualization | Not determined | Gift from Dr. Tomoya Kitajima and Dr. Yusuke Miyanari (Miyanari et al., 2013; Takenouchi et al., 2024) |
| EGFP-PRC1 | PRC1 visualization | Not determined | (Totsuka & Ohsugi, 2020) |
| EGFP-BAF | BAF visualization | Not determined | (Soeda et al., 2016) |
| EGFP-P150-CC1 | Dynein inhibition | Not determined | Gift from Dr. Mineko Kengaku (Wu et al., 2018) |
| Halo-TRIM21 | Trim-Away | 200 | Generated in our laboratory |

Concentrations are those in the injection solution. Not determined indicates that mRNA concentration was not measured.

### Trim-Away

Antibodies were buffer-exchanged into RNase-free water with Amicon Ultra centrifugal filters (UFC503024, 30 kDa MWCO; Merck) to remove sodium azide and glycerol. They were then mixed with Halo-TRIM21 mRNA (200 ng/μL in the injection solution) and co-injected into metaphase II oocytes as described above, at the final concentrations given in Table 2. Injected oocytes were cultured for 5-5.5 h to allow target degradation before fixation, parthenogenetic activation or CDK1 inhibitor treatment. Normal rabbit IgG was injected as a control, and non-injected oocytes were included as additional controls in some experiments.

**Table 2.** Antibodies used for Trim-Away experiments.

| **Antibodies** | **Source** | **Final concentration** |
|---|---|---|
| Normal rabbit IgG | PM035; MBL | ≥0.15 mg/mL |
| anti-Rec8 (rabbit) | Gift from Dr. Tomoya Kitajima | ≥0.15 mg/mL |

### Parthenogenetic activation

Metaphase II oocytes collected 16-18 h after hCG were transferred 18-26 h after hCG into activation medium consisting of M16 medium supplemented with 5-7.5 mM SrCl₂ (193-04182; FUJIFILM Wako) and 5 mM EGTA (E8145; Sigma).

### Drug treatment

Inhibitors were dissolved in dimethyl sulfoxide (DMSO; 13408-64; Nacalai Tesque), stored as single-use aliquots at −20 °C or −80 °C and thawed immediately before each experiment. Working solutions were prepared by diluting stocks in DMSO to 200-fold the final concentration and then 1:200 in M16 medium. Control oocytes received an equivalent concentration of DMSO.

Because some inhibitors were suspected to partition into the oil overlay and thereby lose effective concentration, experiments with these inhibitors were performed under oil-free conditions, with oocytes incubated in 90-100 μL of M16 medium containing the inhibitor or DMSO in individual wells of a round-bottom 96-well plate (3799; Corning). The inhibitors used are listed in Table 3.

**Table 3.** Inhibitors used in this study.

| **Inhibitor** | **Source** | **Storage temperature** | **Concentration in this study** | **In oil/oil-free** |
|---|---|---|---|---|
| Ro-3306 | HY-12529; Cosmo Bio or S7747; Selleck | -80°C | 10 µM, 25 µM | With or without oil |
| Flavopiridol | S1230; Selleck | -80°C | 10 µM | With oil |
| MG132 | 139-18451; FUJIFILM Wako | -20°C | 5 µM (oocytes), 10 µM (HeLa cells) | With oil |
| Nocodazole | M1404; Sigma-Aldrich | -20°C | 12.5 ng/mL | Oil-free |
| Latrunculin A | AG-CN2-0027; AdipoGen Life Sciences | -20°C | 25 µM | Oil-free |

### Immunofluorescence

The zona pellucida was removed with acidic Tyrode’s solution (T1788; Sigma-Aldrich). Oocytes were fixed in 4% paraformaldehyde in PBS for 30 min, permeabilized with 0.2% Triton X-100 (160-24751; FUJIFILM Wako) in PBS for 30 min, washed in PBS containing 0.1% bovine serum albumin (BSA) and 0.05% Tween-20 (0.1% BTP), and blocked in PBS containing 3% BSA and 0.05% Tween-20 (3% BTP) for 2 h, all at room temperature. Primary antibodies, anti-α-tubulin (YOL1/34, sc-53030; Santa Cruz Biotechnology; 1:500) and anti-CENP-A (C51A7, #2048; Cell Signaling Technology; 1:500), were diluted in 3% BTP and applied for 2 h at room temperature. For CENP-A staining, oocytes were treated with Lambda Protein Phosphatase (P0753S; New England Biolabs) for 60 min at 30 °C in the dark before primary antibody incubation.

After washing in 0.1% BTP, oocytes were incubated for 1 h at room temperature with fluorophore-conjugated secondary antibodies (1:500) and Hoechst 33342 (10 μg/mL; H1399; Thermo Fisher Scientific), with or without Alexa Fluor 568 phalloidin (A12380; Invitrogen; 1:500), in PBS containing 1% BSA and 0.05% Tween-20. The secondary antibodies were Alexa Fluor 488 goat anti-rabbit IgG (H+L) (A11034; Invitrogen) and Alexa Fluor 647 donkey anti-rat IgG (H+L) (A78947; Invitrogen). Oocytes were washed in 0.1% BTP and imaged in PBS containing 0.1% BSA.

Images were acquired on a fluorescence microscope (IX70; Olympus) equipped with a 60×/1.30 NA silicone immersion or 20×/0.85 NA oil immersion objective (Olympus) and a cooled CCD camera (CoolSNAP HQ; Roper Scientific), with xenon or mercury lamp excitation. Acquisition and deconvolution of representative images were performed in DeltaVision SoftWoRx (Applied Precision).

### Live-cell imaging

Live-cell imaging was performed on a spinning-disk confocal microscope (CSU-X1; Yokogawa) in an environmental chamber (Tokai Hit) maintained at 37 °C and 5% CO₂, using a 20×/0.85 NA oil or 60×/1.30 NA silicone immersion (Sil) objective (Olympus). Acquisition and processing, including maximum intensity projection of z-stacks, were performed in MetaMorph (Molecular Devices).

With the 60× Sil objective, 16 optical sections were acquired at 1-μm intervals over a depth of 15 μm. With the 20× oil objective, 16-17 sections were acquired at 5-μm intervals over 75-80 μm. Images were acquired at 1-min intervals, except for nuclear envelope reformation assays using EGFP-BAF (2 min) and in vitro maturation experiments (15 min).

In some experiments with the 60× Sil objective, oocytes were held in a fixed position and orientation with a holding pipette. To begin drug treatment or parthenogenetic activation during imaging, a drop of equal volume containing twofold-concentrated drug solution or strontium-containing activation medium was placed next to the drop containing the oocyte, and the two were merged during acquisition so that treatment began without interrupting imaging.

For HeLa cells, H2B-EGFP-expressing cells were cultured overnight in glass-bottom dishes at 37 °C in 5% CO₂ and then incubated with 10 μM MG132 for 60 min to induce metaphase arrest. Metaphase-arrested cells were identified microscopically, and Ro-3306 was added directly to the medium to a final concentration of 25 μM while maintaining 10 μM MG132. Time-lapse images were acquired with the 20×/0.85 NA oil objective at 30-s intervals for 60 min, with 16 optical sections at 1-μm intervals over 15 μm.

### Image analysis

Images were analysed in Fiji (Schindelin et al., 2012). Drift during live-cell imaging was corrected with the HyperStackReg plugin (Sharma, 2018) using a rigid-body transformation model, with one or more channels containing stable structural landmarks as references and the calculated transformations applied to all channels. Fluorescence intensities were quantified on raw image data before deconvolution.

### Quantification

#### Quantification of nuclear envelope formation timing

Nuclear envelope formation was defined as the time at which EGFP-BAF fluorescence intensity reached its peak, measured from anaphase II onset in parthenogenetically activated oocytes and from Ro-3306 addition in CDK1-inhibited oocytes. The whole oocyte was selected manually as a region of interest (ROI) in Fiji, and maximum EGFP-BAF intensity within the ROI was measured at each time point with a Fiji macro. The resulting time series was smoothed with a five-point median filter in Python, and the time point of highest intensity in the filtered series was taken as the peak.

#### Chromosome migration

Chromosome migration was assessed 60 min after Ro-3306 treatment in metaphase II oocytes and 45 min after treatment in metaphase I oocytes. Oocytes were classified as showing complete migration, when all chromosomes had departed from the spindle midzone, incomplete migration, when chromosome movement occurred but one or more chromosomes remained near the midzone, or no migration, when no movement was detected.

#### Spindle microtubule intensity

Oocytes were positioned with the spindle axis parallel to the imaging plane and the spindle at the equatorial plane of the oocyte. Spindle microtubules were visualized by α-tubulin immunostaining, and z-stacks covering the entire spindle were acquired at 0.5-μm intervals over a depth of 20 μm and processed by sum intensity projection. Integrated fluorescence intensity was measured in Fiji within a rectangular ROI of 42 × 21 μm encompassing the spindle. Background intensity was measured with an identically sized ROI placed outside the spindle in the same oocyte and subtracted.

#### Statistical analysis

Statistical analyses were performed in Python. The tests used for each experiment are given in the corresponding figure legends. Each independent experiment represents a separate oocyte collection and experimental procedure performed on a different day. Where indicated, tests were performed on the mean values of independent experiments rather than on measurements from individual oocytes. P values below 0.05 were considered significant. Significance is indicated in the figures as ns, not significant; *, P < 0.05; **, P < 0.01; ***, P < 0.001; ****, P < 0.0001.

## Acknowledgements

We thank Masatoshi Hara, Tomo Kondo, and Ryohei Nakamura for valuable discussions and helpful advice on experimental work. We are also grateful to Tomo Kondo for constructing the plasmids encoding Lifeact-mCherry, EGFP-MAP4, H2B-mClover, and Halo-TRIM21. We thank Kazuo Yamagata for providing the pcDNA3.1-pA vector, Hiroshi Kimura for the plasmid encoding mRFP1-tagged histone H2B, Tomoya Kitajima for the plasmid encoding 3×EGFP-TRF1 and the anti-Rec8 antibody, Tomoya Kitajima and Yusuke Miyanari for the plasmid encoding TALE(MajorSatellite)-tdTomato, and Mineko Kengaku for the plasmid encoding EGFP-P150-CC1. This work was supported by the Japan Society for the Promotion of Science (JSPS) KAKENHI (grant nos. 26H01041, 24H02033, 23K27178, and 23K18091). We also acknowledge support from WINGS-LST, the University of Tokyo.

## Author contributions

M.K. and M.O designed the research. M.K. performed all experiments and data analysis. M.K. and M.O. wrote the manuscript.

